# Homogeneity-prioritized atlas-guided parcellation for individualized brain atlases

**DOI:** 10.64898/2026.12.02.770811

**Authors:** Junchen Zhou, Siqi Yang, Wenxia Li, Ao Xie, Jiao Li, Wei Liao, Changsong Zhou

## Abstract

Brain atlases are fundamental for mapping functional architecture of the human brain. Widely used population-based atlases offer a common reference for neuroimaging studies, but they may not capture meaningful differences in functional organization across individuals. This limitation highlights the need for parcellation methods that reflect subject-specific functional boundaries. The recently proposed atlas-guided parcellation (AGP) applies uniform region-growing rules that ignore regional differences in functional homogeneity. Here, we introduce a homogeneity-prioritized AGP (HAGP) framework that preferentially expands parcels with greater functional homogeneity. In a healthy cohort, HAGP improved individual-specific topographic fingerprinting and within-parcel functional homogeneity, and generated stable individualized atlases from shorter scan durations. In an autism spectrum disorder cohort, HAGP-derived features achieved better classification performance than AGP- and prior-atlas-derived features, suggesting greater sensitivity to disorder-related functional alterations. Similar benefits were observed in an independent dataset, at a different parcellation scale, and with an alternative atlas. Together, these results support HAGP as a robust and generalizable approach to individualized brain parcellation, with potential applications in clinical and precision neuroscience.

## Introduction

Brain atlases delineate anatomically distinct or functionally specialized regions, serving as a fundamental tool for characterizing the complex functional architecture of the human brain (Eickhoff et al., 2018; Glasser et al., 2016; Zhou, Li, Xu, et al., 2026). By partitioning the brain into discrete parcels, brain atlases support the examination of functional segregation within specialized regions while also facilitating the investigation of interactions between them from an integrative perspective (Cohen & D’Esposito, 2016; Wang et al., 2021). Brain atlases also reduce the dimensionality of resting-state functional magnetic resonance imaging (rs-fMRI) data (Biswal & Uddin, 2025; Dhamala et al., 2023), supporting computational modeling at the individual level and statistical inferences at the group level (Eickhoff et al., 2018; M. Li et al., 2019). Population-based atlases capture canonical brain organization across individuals (Craddock et al., 2012; Fan et al., 2016; Glasser et al., 2016). However, their one-size-fits-all nature may obscure subject-specific functional boundaries, limiting the identification of personalized neuromarkers and the development of precision neuroscience (Kong et al., 2021; Levi et al., 2023; Meng et al., 2021).

Substantial inter-individual variability is evident in brain microstructure, anatomy, and functional organization (Li et al., 2021; Mueller et al., 2013; Wang & He, 2024), manifesting as differences in the size, shape, location, and connectivity profiles of brain parcels (Kong et al., 2021; Levi et al., 2023). To capture these differences, several individualized parcellation methods have been developed (C. Li et al., 2025). One promising strategy is to adapt a population-based atlas to an individual’s rs-fMRI data, which preserves parcel label correspondence across subjects at relatively low computational cost (Li et al., 2022; Ma et al., 2022). A representative implementation is the recently proposed atlas-guided parcellation (AGP), which iteratively grows each parcel according to functional connectivity (FC) similarity (Li et al., 2022). However, AGP applies uniform growth rules to all parcels, despite regional differences in functional homogeneity. Here we introduce homogeneity-prioritized AGP (HAGP), which adaptively prioritizes the growth of parcels with greater local homogeneity.

We hypothesized that this adaptive strategy would improve functional homogeneity and individual-specific topographic fingerprinting. We first evaluated HAGP using the Schaefer-400 functional atlas (Schaefer et al., 2018) in 21 healthy participants scanned four times over six months. We assessed topographic fingerprinting and functional homogeneity, and further examined inter-individual parcel homology, robustness to scan length, and classification performance in autism spectrum disorder (ASD). We also tested generalizability of HAGP in an independent dataset, at a different parcellation scale, and with an alternative atlas. Across these analyses, HAGP outperformed AGP, supporting its use as a tool for generating individualized, functionally homogeneous atlases while retaining comparability across subjects.

## Methods

### Participants and data acquisition

This study included three independent cohorts: a longitudinal cohort from the University of Electronic Science and Technology of China (UESTC) (Li et al., 2021), a replication cohort from the 7-Tesla test-retest dataset of the Human Connectome Project (HCP) (Van Essen et al., 2013), and a clinical cohort of patients with ASD and healthy controls (HCs) from the New York University (NYU) site of the Autism Brain Imaging Data Exchange I (ABIDE I) dataset (Di Martino et al., 2014). Acquisition parameters for each cohort are listed below.

#### UESTC longitudinal cohort

We included 21 healthy young adults (age = 23.95 ± 1.88 years, mean ± sd; 12 females; all right-handed). All participants completed four MRI sessions within six months (on days 14, 30, and 180 from enrollment) at UESTC. Each session included one T1-weighted (T1w) scan and two rs-fMRI scans.

The T1w images were acquired on a 3-Tesla GE Discovery 750 MRI scanner using a 3D fast spoiled gradient-recalled echo sequence: repetition time (TR) = 5.852 ms, echo time (TE) = 1.96 ms, flip angle = 12°, field of view (FOV) = 256 × 256 mm^2^, in-plane matrix = 256 × 256, slice thickness = 1 mm, and 154 slices.

The rs-fMRI images were acquired on the same scanner using an echo-planar imaging (EPI) sequence: TR = 2,000 ms, TE = 30 ms, flip angle = 90°, FOV = 240 × 240 mm^2^, in-plane matrix = 64 × 64, slice thickness = 3.2 mm, no interslice gap, and 43 transverse slices. Each session included two rs-fMRI scans, 905 volumes per scan. The same protocol was used across all four sessions. Further details of this cohort have been reported previously (Li et al., 2021).

#### HCP 7-Tesla test-retest cohort

We analyzed 102 young adults from the HCP S1200 release 7-Tesla test-retest cohort. All participants completed four rs-fMRI scans of 900 volumes each and had a root mean square head displacement below 0.8 mm (half of a voxel width) across the four scans. The scans (REST1_PA, REST1_AP, REST2_PA and REST2_AP) were acquired two per day.

The rs-fMRI images were acquired on a Siemens Magnetom 7-Tesla scanner using a gradient-echo EPI sequence: TR = 1,000 ms, TE = 22.2 ms, flip angle = 45°, multiband factor = 5, FOV = 208 × 208 mm^2^, in-plane matrix = 130 × 130, slice thickness = 1.6 mm, and 85 slices. Further details have been reported previously (Van Essen et al., 2013).

#### ASD cohort

The cohort comprised 62 patients with ASD and 94 demographically matched HCs from the NYU site of ABIDE I dataset (Di Martino et al., 2014). Demographics are summarized in Table 1.

**Table 1.** Demographics of ASD cohort.

| Patients (N) | Controls (N) | Age |  |  | Sex |  |  |
|  |  | Patient | Control | *P* value<sup>a</sup> | Patient (M/F) | Control (M/F) | *P* value<sup>b</sup> |
|---|---|---|---|---|---|---|---|
| 62 | 94 | 15.14 (6.69) | 15.94 (6.10) | 0.22 | 53/9 | 59/35 | 0.08 |

The values were mean (sd). <sup>a</sup>Wilcoxon Rank-Sum Test, <sup>b</sup>Chi-squared test.

The T1w images were acquired on a 3-Tesla Siemens Allegra MRI scanner: TR = 2,530 ms, TE = 3.25 ms, flip angle = 7°, FOV = 256 × 256 mm^2^, in-plane matrix = 256 × 256, slice thickness = 1.33 mm, and 128 slices.

The rs-fMRI images were acquired on the same scanner: TR = 2,000 ms, TE = 15 ms, flip angle = 90°, FOV = 192 × 240 mm^2^, in-plane matrix = 64 × 80, slice thickness = 4 mm, and 33 slices. Each scan comprised 180 volumes.

### Data preprocessing

#### UESTC longitudinal cohort

The rs-fMRI data were preprocessed with the DPARSF toolbox (Yan & Zang, 2010). For each scan, the first five volumes were discarded to allow signal stabilization. Slice-timing correction and realignment were applied to the remaining 900 functional volumes. Each subject’s T1w image was co-registered to the mean functional image. The mean cerebrospinal fluid (CSF) signal and 24 rigid-body motion parameters (Friston et al., 1996) were regressed out. To avoid elimination of important neural signals, we did not regress out white matter and global signals (Hahamy et al., 2014; J. Li et al., 2019; Zhou, Li, Luo, et al., 2026). And the time series were band-pass filtered at 0.01−0.1 Hz (Biswal et al., 1995). Functional images were normalized to Montreal Neurological Institute (MNI) space and resampled to 3 mm isotropic resolution. To avoid cross-tissue blurring between grey matter (GM) and white matter (Li et al., 2026; Zhou, Li, Luo, et al., 2026), spatial smoothing was restricted to the GM mask defined by the Schaefer-400 atlas (Schaefer et al., 2018), using a 6 mm full-width half-maximum (FWHM) Gaussian kernel. The two scans of each session were concatenated to form a 1,800-volume time series.

#### HCP 7-Tesla test-retest cohort

The rs-fMRI data were first preprocessed through the HCP fMRI Volume pipeline (Van Essen et al., 2013) and then resampled to 3 mm isotropic resolution to match the UESTC rs-fMRI data. The mean CSF signal and 12 rigid-body motion parameters were regressed out. And the time series were band-pass filtered at 0.01−0.1 Hz. Spatial smoothing was applied within the GM mask using a 6 mm FWHM Gaussian kernel. Each AP/PA pair was demeaned and concatenated into a 1,800-volume time series, separately for the test and retest datasets.

#### ASD cohort

The rs-fMRI data were preprocessed with the DPARSF toolbox. After discarding the first ten volumes, slice-timing correction and realignment were applied to the remaining volumes, yielding 170 volumes per scan. T1w images were co-registered to the mean functional image. The mean CSF signal and 24 rigid-body motion parameters were regressed out, and the time series were band-pass filtered at 0.01−0.1 Hz. Functional images were normalized to MNI space, resampled to 4 mm isotropic resolution and smoothed within the GM mask with an 8 mm FWHM Gaussian kernel.

### Homogeneity-prioritized atlas-guided parcellation algorithm

The HAGP pipeline is illustrated in Fig. 1. HAGP requires a predefined atlas as a prior. In the primary analysis, we used the Schaefer-400 atlas (Schaefer et al., 2018) as prior atlas. For each parcel, the seed (functional center) was defined as the voxel whose time series correlated most strongly with the parcel-averaged time series (Pearson’s *r*). A voxel-wise FC matrix was then computed from pairwise Pearson’s correlations between all voxels within the GM mask defined by the prior Schaefer-400 atlas. Parcels were grown from their seeds by iterative region growing. At each iteration, all unassigned voxels adjacent to at least one parcel (that is, within the 26-neighborhood of a parcel boundary voxle) were identified, and the mean correlation of each such voxel with all voxels of each adjacent parcel was calculated. The eligible voxel with the highest mean correlation was assigned to the corresponding parcel, provided that this correlation exceeded a dynamically adjusted threshold. If no candidate exceeded the current threshold, the threshold was lowered in steps of 0.01 from the initial value of 1.00 until at least one voxel qualified. This adaptive thresholding distinguishes HAGP from the original AGP (Li et al., 2022). HAGP allows parcels with greater internal coherence to expand earlier, whereas less homogeneous parcels expand only as the threshold becomes more permissive. After each assignment, the neighbor list and connectivity profiles of the affected parcel were updated, and the procedure continued until every voxel in the GM mask had been assigned.

**Figure 1.**
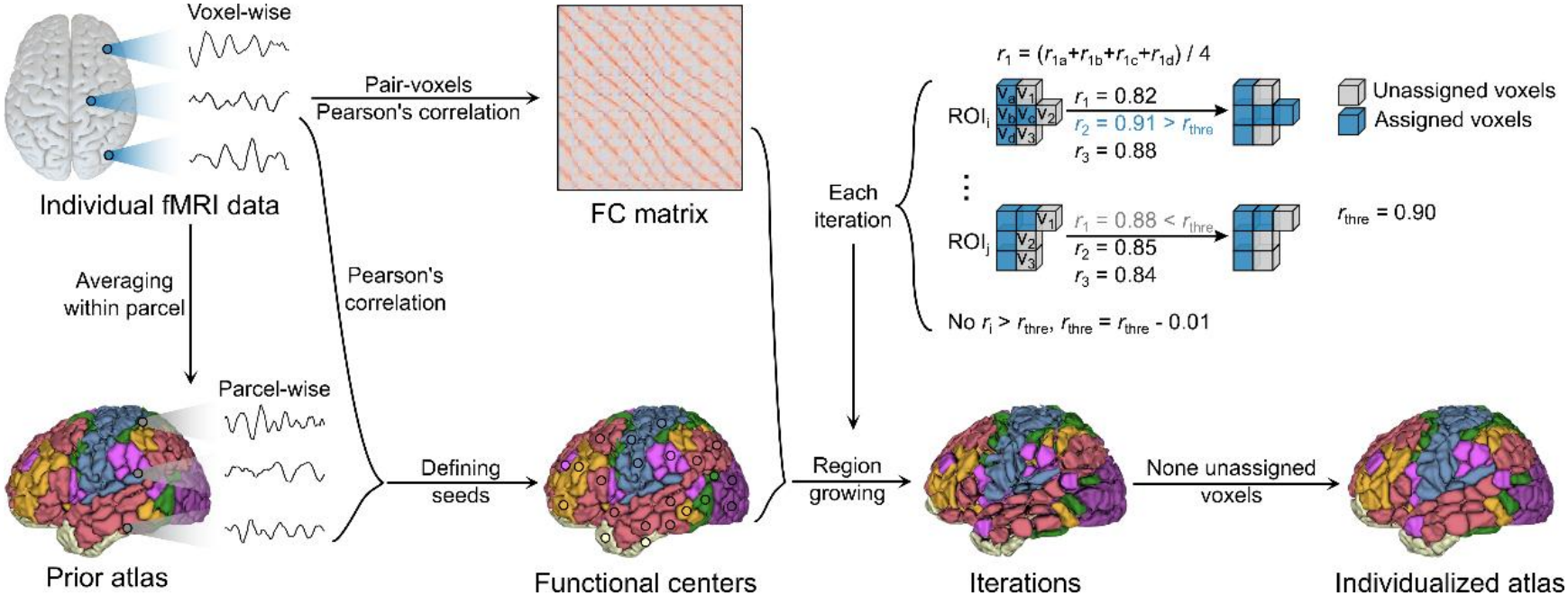
Overview of the Homogeneity-prioritized atlas-guided parcellation framework. The pipeline begins with a prior atlas. For each parcel, the seed is identified as the voxel with the highest Pearson’s correlation coefficient with the parcel-averaged time series. A voxel-wise FC matrix is computed from each participant’s rs-fMRI data. An iterative region-growing algorithm then proceeds. At each iteration, for every unassigned boundary voxel, the mean correlation coefficient to each adjacent parcel is calculated. The eligible voxel with the highest mean correlation coefficient is assigned to the corresponding parcel if its correlation coefficient exceeds the dynamic threshold. The threshold starts at 1.00 and decreases in steps of 0.01 until at least one voxel qualifies, allowing more functionally homogeneous parcels to expand preferentially. After each assignment, the neighbor lists and parcel FC profiles are updated. This process continues until all voxels within the mask defined by the prior atlas are assigned. All 3D brain atlases were rendered with ITK-SNAP (Yushkevich et al., 2016).

### Topographic fingerprinting

To quantify how faithfully each method captured subject-specific functional topography (Kong et al., 2021; Li et al., 2022; Ma et al., 2022), we measured individual identifiability using Dice coefficients between individualized atlases obtained in different sessions. For the UESTC longitudinal cohort (4 sessions × 21 subjects = 84 atlases), an 84 × 84 identifiability matrix was constructed, and the separation between within-subject and between-subject similarity was quantified with Cohen’s *d*. A larger effect size indicates that a subject’s atlases are more distinguishable from those of other subjects, that is, stronger fingerprinting (Ma et al., 2022; Qiu et al., 2022). Cohen’s *d* was calculated as:

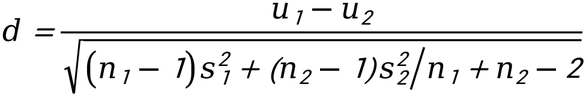

where *u*_1_ and *s*_1_ are the mean and standard deviation of the similarity between scans of the same subject (within-subject), and *u*_2_ and *s*_2_ are the corresponding values for scans of different subjects (between-subject), and *n*_1_ and *n*_2_ are the numbers of within- and between-subject pairs, respectively. Identifiability was compared between HAGP and AGP with a paired *t*-test.

### Inter-individual parcel homology

Individualized atlases should retain sufficient spatial correspondence with the prior atlas for group-level inferences to remain valid (Li et al., 2023; M. Li et al., 2019). We quantified this correspondence with Dice coefficients between each parcel of an individualized atlas and its counterpart in the prior Schaefer-400 atlas (Yang et al., 2020). The Dice coefficient was calculated as:

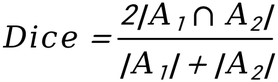

where *A*_1_ and *A*_2_ are the adjacency matrices of prior atlas and individualized atlases, respectively. Parcels with the same label were considered homologous, and parcels with different labels non-homologous (Fig. 3b). For each subject, Dice coefficients were averaged separately for homologous and non-homologous parcels. For non-homologous parcels, only non-zero values were included. Homologous and non-homologous parcels were then compared with a two-sample *t*-test.

**Figure 2.**
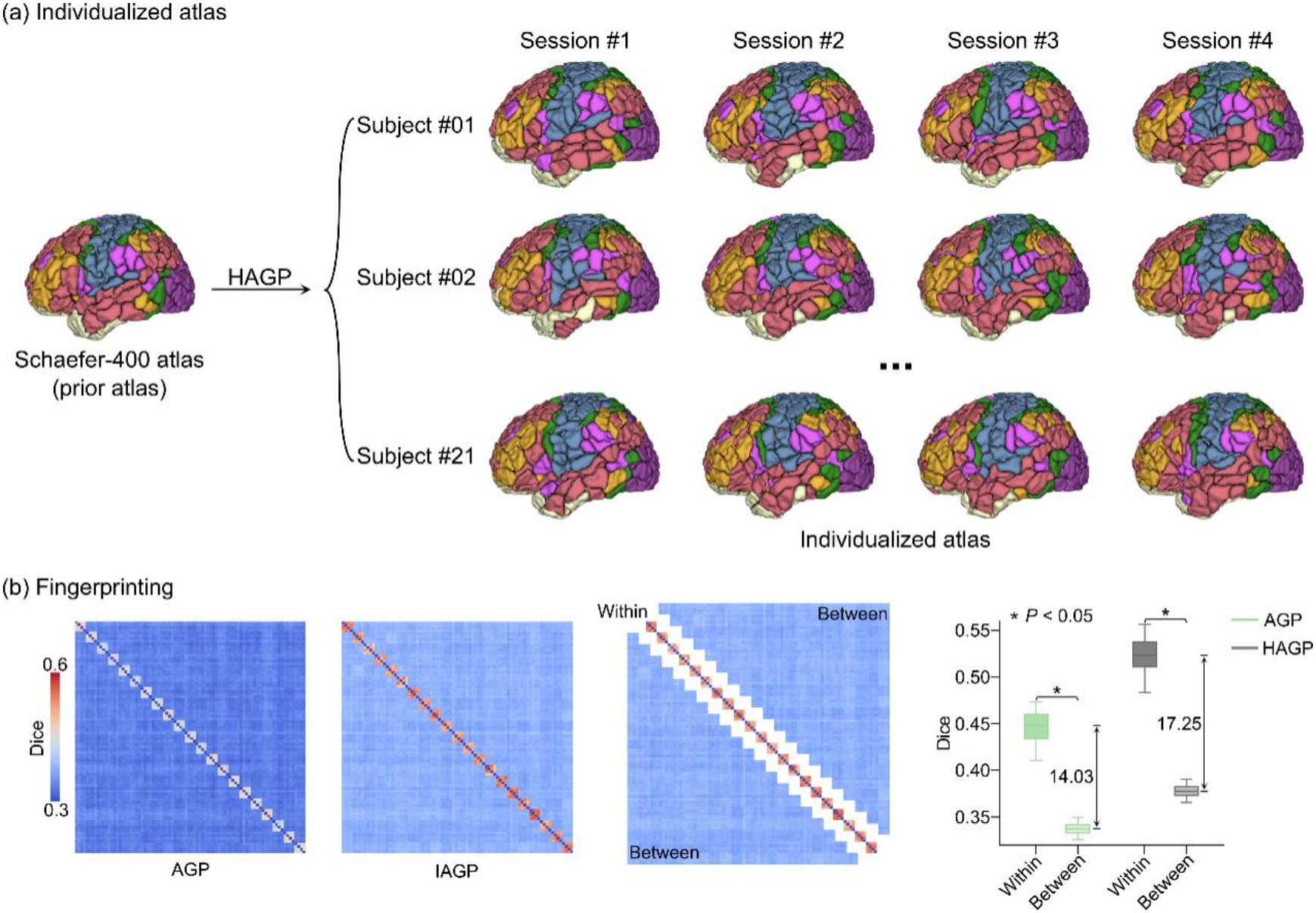
Individualized atlases and topographic fingerprinting. **(a)** Representative HAGP atlases for three subjects in the UESTC longitudinal cohort, shown across four sessions and generated with the Schaefer-400 atlas as prior. **(b)** Identifiability matrix (84 × 84) showing Dice similarity between all pairs of atlases from 21 subjects across 4 sessions. Diagonal entries (within-subject pairs) show higher similarity than off-diagonal entries (between-subject pairs) for both methods. The separation between within- and between-subject similarity is larger for HAGP than for AGP, indicating more distinctive individual-specific functional topography.

**Figure 3.**
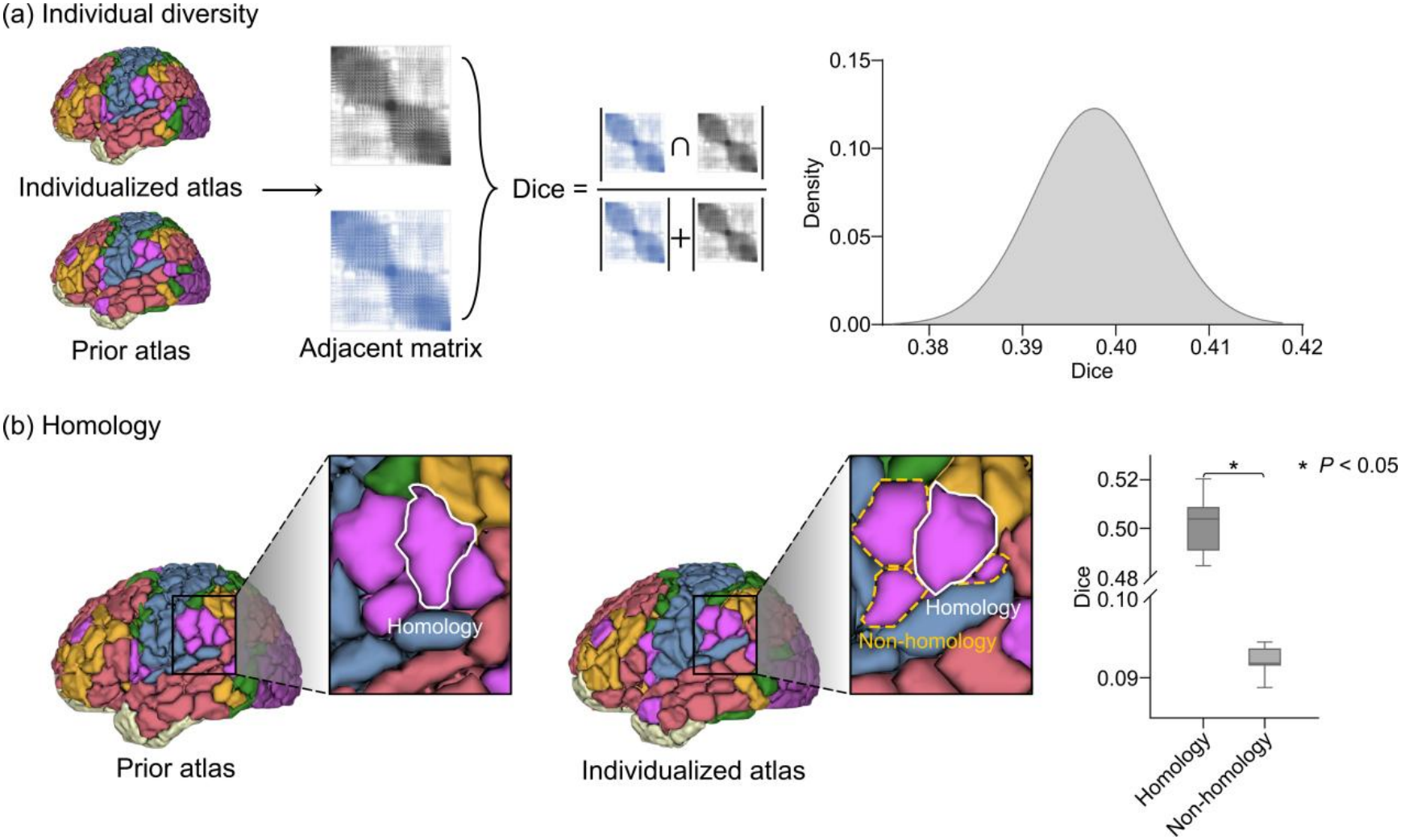
Inter-individual parcel homology. **(a)** Spatial correspondence between individualized atlases and the prior Schaefer-400 atlas, quantified by Dice coefficient (mean ± sd = 0.397 ± 0.006). **(b)** Dice coefficients for homologous parcels (sharing the same label) and non-homologous parcels. Homologous parcels overlap the prior atlas more closely than non-homologous parcels (0.501 ± 0.010 versus 0.092 ± 0.001; two-sample *t*-test, *P* < 0.05), indicating that HAGP preserves label correspondence across subjects.

### Functional homogeneity

Functional homogeneity was quantified using two complementary metrics. First, functional connectivity homogeneity was computed as the mean Pearson’s correlation coefficients across all within-parcel voxel pairs (Gordon et al., 2016; Schaefer et al., 2018). For each subject, a parcel-size-weighted average was then taken across parcels:

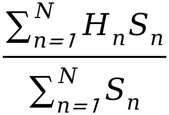

where *H*_n_ is the functional connectivity homogeneity of parcel *n* and *S*_n_ is the number of voxels in parcel *n*. This measure captures the internal consistency of rs-fMRI signals within parcels but does not account for between-parcels differences (C. Li et al., 2025). We therefore also computed the distance-controlled boundary coefficient (DCBC), which measures the difference between mean within-parcel and between-parcel FC for voxel pairs separated by a fixed Euclidean distance (Zhi et al., 2022):

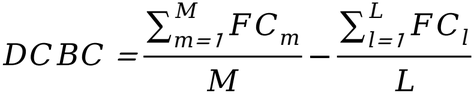

where *FC*_m_ is the within-parcel FC of voxel pair *m* and *M* is the number of voxel pairs within a parcel, *FC*_l_ is the between-parcel FC of voxel pair *l* and *L* is number of voxel pairs across different parcels. Larger positive DCBC values indicate that parcel boundaries follow underlying functional transitions, that is, greater within-parcel homogeneity and between-parcel heterogeneity (Tian et al., 2022; Zhi et al., 2022). DCBC was computed for voxel pairs separated by 3 mm, matching the rs-fMRI data resolution, to capture fine-grained functional boundaries. HAGP was compared with AGP and with the prior Schaefer-400 atlas using paired *t*-tests with false discovery rate (FDR) correction.

### Robustness to scan length

FC estimates become more reliable with longer acquisitions (Birn et al., 2013; Ooi et al., 2025), yet long scans are often impractical in clinical populations or task-based studies (Poldrack et al., 2013; Specht, 2020). To assess the HAGP under data-limited conditions, we compared its robustness with AGP’s robustness across different scan lengths. For each subject in the first session of the UESTC cohort, the full 1,800-volume time series was divided into progressively shorter segments, from 180 to 1,620 volumes in steps of 180 volumes. At each length, individual atlases were generated with HAGP and AGP, and the Dice coefficient between each shortened-data atlas and the reference atlas derived from the full-length data was calculated, quantifying how closely each method recovered the stable individualized architecture. At each data length, Dice coefficients were compared between methods with paired *t*-tests across subjects, with FDR correction across scan lengths. A higher Dice coefficient indicates closer agreement with the full-data reference and therefore more rapid convergence to a stable individualized atlas with less data.

### Autism spectrum disorder classification

Because ASD is clinically and biologically heterogeneous (Di Martino et al., 2014), group-level prior atlases may obscure alterations expressed at the level of individual functional boundaries. We therefore tested whether individualized parcellation improves the detection of ASD-related alterations relative to a group-level prior atlas (Meng et al., 2021). Each subject’s fMRI data was parcellated with three schemes: the prior Schaefer-400 atlas, AGP-derived individualized atlases and HAGP-derived individualized atlases. For each scheme, parcel-wise amplitude of low-frequency fluctuations (ALFF), a measure of regional spontaneous neural activity (Yu-Feng et al., 2007), was computed within the 0.01−0.1 Hz band. ALFF was selected because alterations in ASD have been reported previously (Guo et al., 2017). Then, parcel-wise ALFF features were submitted to a linear support vector machine (SVM) to discriminate patients with ASD from HCs (Cortes & Vapnik, 1995). Ten-fold cross-validation was used, with 15 or 16 participants per fold. To reduce potential bias from random fold assignment (Liao et al., 2018), the entire cross-validation procedure was repeated 200 times. In each iteration, one-fold served as the test set and the remaining nine folds as the training set. Performance was evaluated with accuracy, precision, recall, F1-score, and the area under the curve of receiver operating characteristic curve (AUC). Paired *t*-tests with FDR correction were used to compare HAGP-derived features with AGP-derived and prior-atlas-derived features for each metric.

### Validation analyses

To assess generalizability, the core analyses were repeated (1) in an independent dataset (the HCP 7-Tesla test-retest cohort), (2) at a different parcellation scale (the Schaefer-200 atlas), and (3) with an alternative atlas (the Craddock-400 atlas) (Craddock et al., 2012).

## Results

### HAGP improves topographic individual identifiability

Individualized atlases generated by HAGP retained the broad network topology of the group-level prior but differed across subjects in parcel size, shape and boundary (Fig. 2a). To quantify this individual specificity, we computed Dice similarity between all pairs of atlases in the UESTC longitudinal cohort (4 sessions × 21 subjects = 84 atlases) and summarized the separation of within- and between-subject similarity with Cohen’s *d*. Within-subject similarity exceeded between-subject similarity for both AGP and HAGP methods (Fig. 2b). The separation was larger for HAGP than for AGP (Cohen’s *d* = 17.25 versus 14.03), indicating that HAGP captured more distinctive individual-specific functional topography.

### HAGP preserves inter-individual parcel homology

Individualized atlases showed moderate spatial correspondence with the prior Schaefer-400 atlas (Dice coefficient = 0.397 ± 0.006; Fig. 3a). However, correspondence varied across parcels. Specifically, parcels retaining the same label (homologous parcels) overlapped the prior atlas more closely than parcels with different labels (non-homologous parcels; Dice coefficient = 0.501 ± 0.010 versus 0.092 ± 0.001; two-sample *t*-test, *P* < 0.05; Fig. 3b). HAGP therefore preserved label correspondence across subjects, a prerequisite for group-level inference and direct cross-subject comparison.

### HAGP improves functional homogeneity and boundary sharpness

Parcel quality was assessed with two complementary metrics. Functional connectivity homogeneity was higher for HAGP than for both the prior Schaefer-400 atlas and AGP (all *P*_FDR_ < 0.05; Fig. 4a), indicating more consistent rs-fMRI signals within parcels. The DCBC, which contrasts within- and between-parcel FC for voxel pairs separated by 3 mm distance, was also higher for HAGP than for both comparators (all *P*_FDR_ < 0.05; Fig. 4b), indicating that parcel boundaries generated by HAGP follow intrinsic functional transitions more closely.

**Figure 4.**
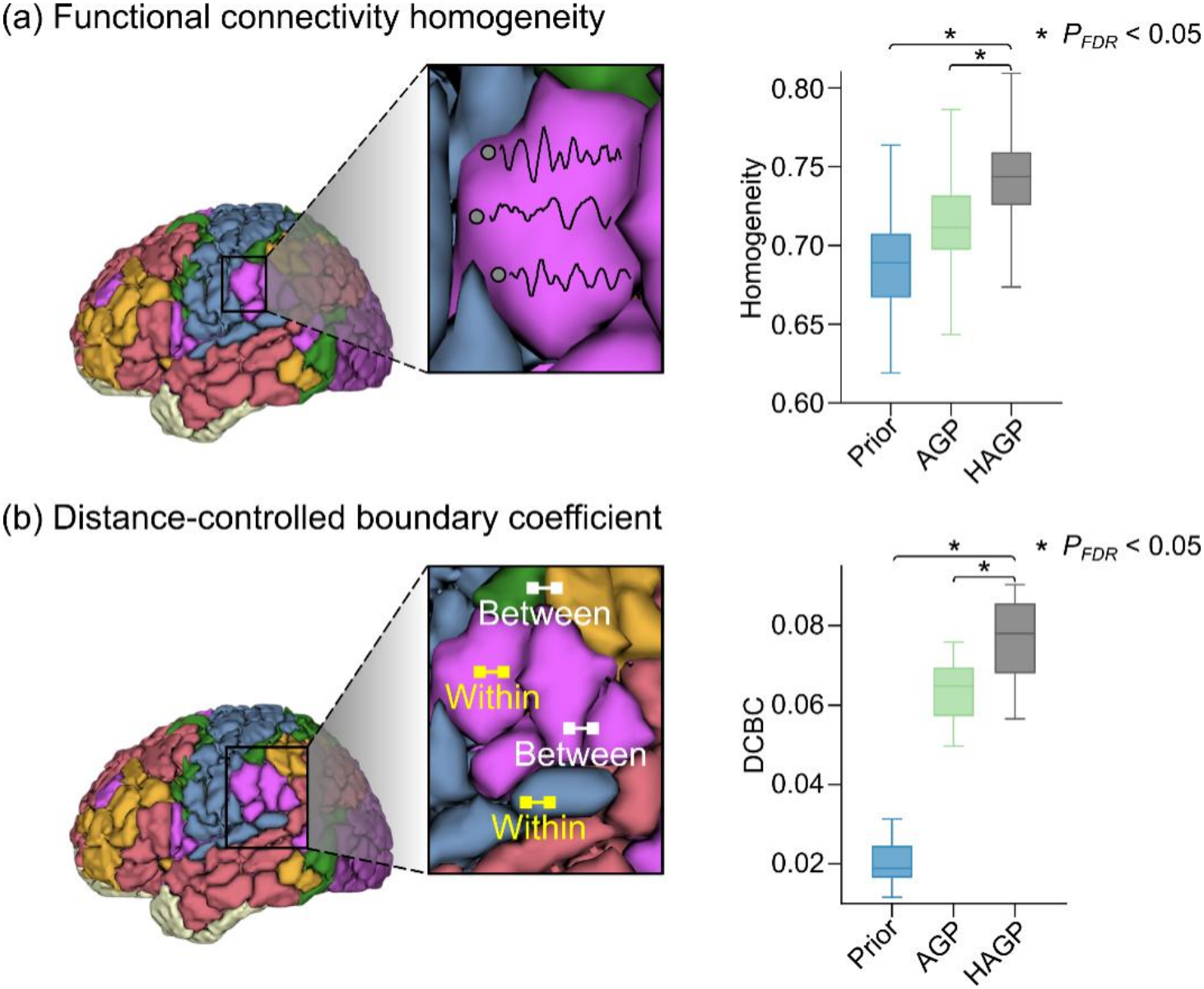
Functional homogeneity and boundary sharpness of individualized atlas. **(a)** Functional connectivity homogeneity, calculated as the mean FC among all within-parcel voxel pairs. HAGP yields higher homogeneity than the prior Schaefer-400 atlas and AGP (all *P*_FDR_ < 0.05). **(b)** Distance-controlled boundary coefficient (DCBC), calculated as the difference between mean within-parcel and between-parcel FC for voxel pairs separated by 3 mm. Higher DCBC indicates closer alignment of parcel boundaries with intrinsic functional transitions. HAGP yields higher DCBC than the prior Schaefer-400 atlas and AGP (all *P*_FDR_ < 0.05).

### HAGP is more robust to scan length

To test whether HAGP tolerates shorter acquisitions, we generated atlases from progressively shorter segments of the 1,800-volume time series (180–1,620 volumes in steps of 180 volumes) and compared each atlas with the reference atlas built from the full data (Fig. 5, left). We compared each resulting atlas with the reference atlas generated from the full-length data (1,800 volumes). At every segment length, HAGP atlases were closer to the full-data reference than AGP atlases (all *P*_FDR_ < 0.05; Fig. 5, right), indicating faster convergence to a stable individualized atlas and a lower data requirement.

**Figure 5.**
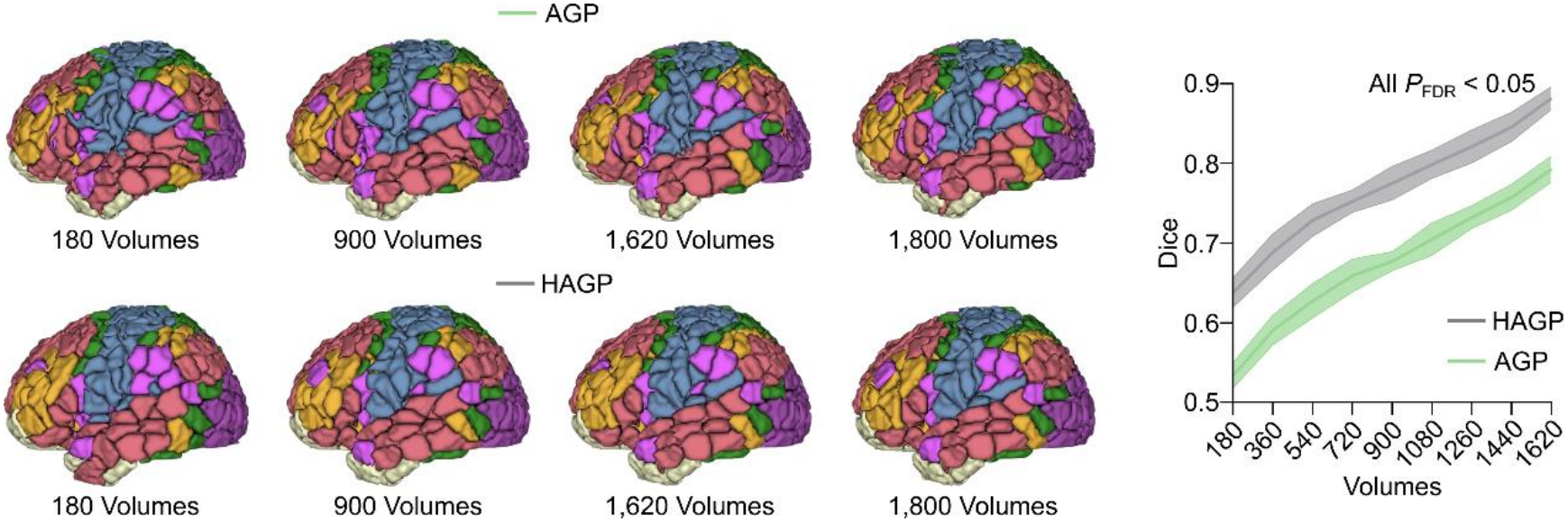
Robustness to shorter scan lengths. Individualized atlases were generated from progressively shorter segments of the full-time series (180–1,620 volumes in steps of 180 volumes). For each segment length, the Dice coefficient was calculated between atlases derived from the shortened data and the reference atlas derived from the full dataset. HAGP yielded higher Dice coefficients than AGP at every scan length (all *P*_FDR_ < 0.05).

### HAGP improves ASD classification

Because HAGP performed well with shorter acquisitions, we asked whether it also improved the detection of ASD-related alterations. Parcel-wise ALFF features were extracted with the prior Schaefer-400 atlas and with AGP- and HAGP-derived atlases (Fig. 6a) and used to train a linear SVM distinguishing patients with ASD from HCs. Classification performance was estimated with ten-fold cross-validation repeated 200 times. HAGP-derived features outperformed both AGP- and prior-atlas-derived features on all five metrics (accuracy, precision, recall, F1 score and AUC; all *P*_FDR_ < 0.05; Fig. 6b), indicating that individualized boundaries improved the detection of ASD-related alterations in regional spontaneous activity.

**Figure 6.**
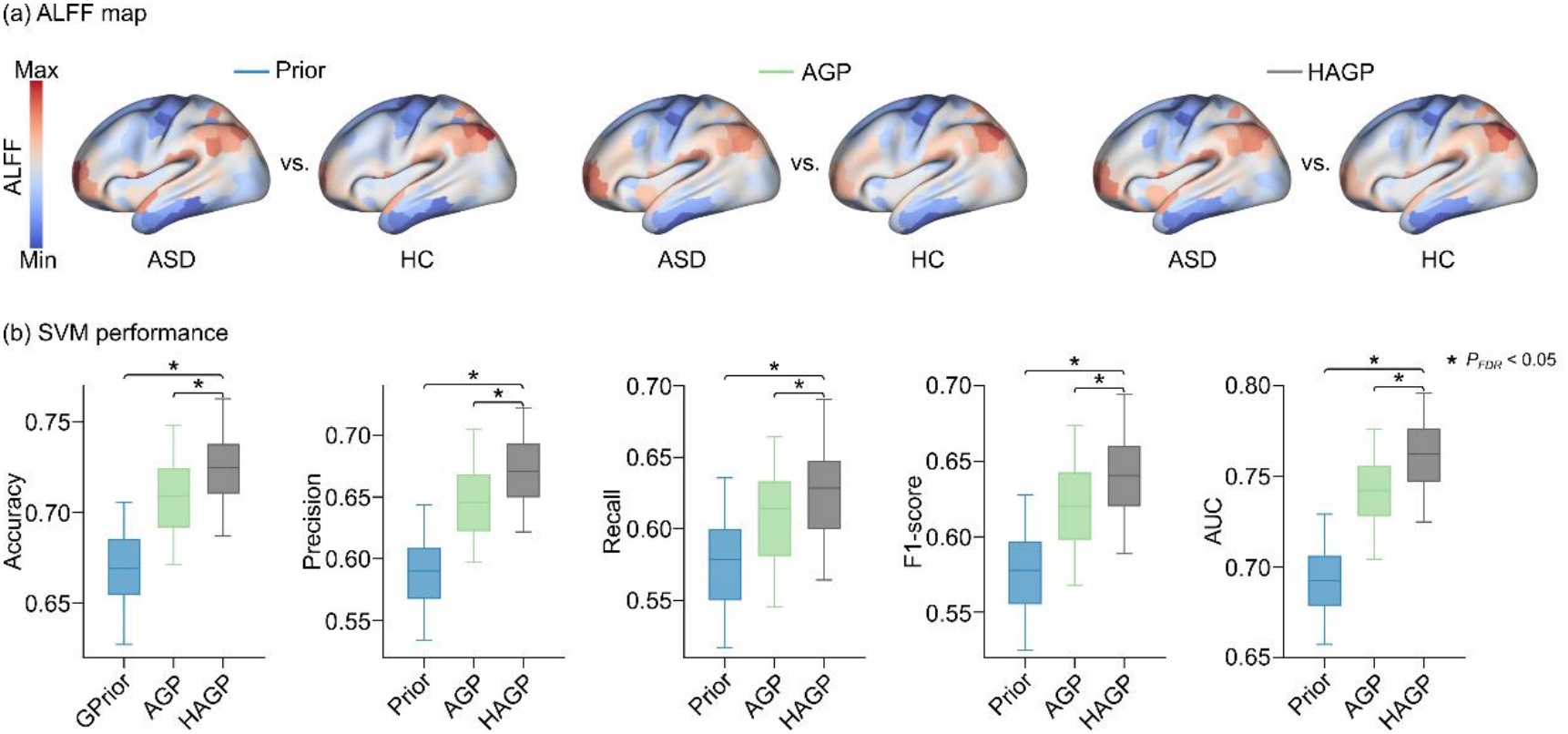
ASD classification using ALFF. **(a)** For each subject, parcel-wise ALFF feature were extracted with three parcellation schemes (prior Schaefer-400 atlas, AGP, and HAGP). A linear SVM with ten-fold cross-validation, repeated 200 times, was used to classify participants with ASD and HCs. **(b)** Classification performance was evaluated using accuracy, precision, recall, F1-score, and AUC. HAGP-derived features outperformed AGP-derived and prior-atlas-derived features on all metrics (all *P*_FDR_ < 0.05).

### HAGP generalizes across datasets, scales, and atlases

Finally, we asked whether these advantages extend beyond the primary setting. Core analyses were repeated in the independent HCP 7-Tesla test-retest cohort (Fig. 7a), at a different parcellation scale (Schaefer-200 atlas; Fig. 7b), and with an alternative atlas (Craddock-400 atlas; Fig. 7c). HAGP outperformed AGP on all evaluated metrics in each setting, indicating that its advantages are not tied to a particular dataset, parcellation scale or atlas.

**Figure 7.**
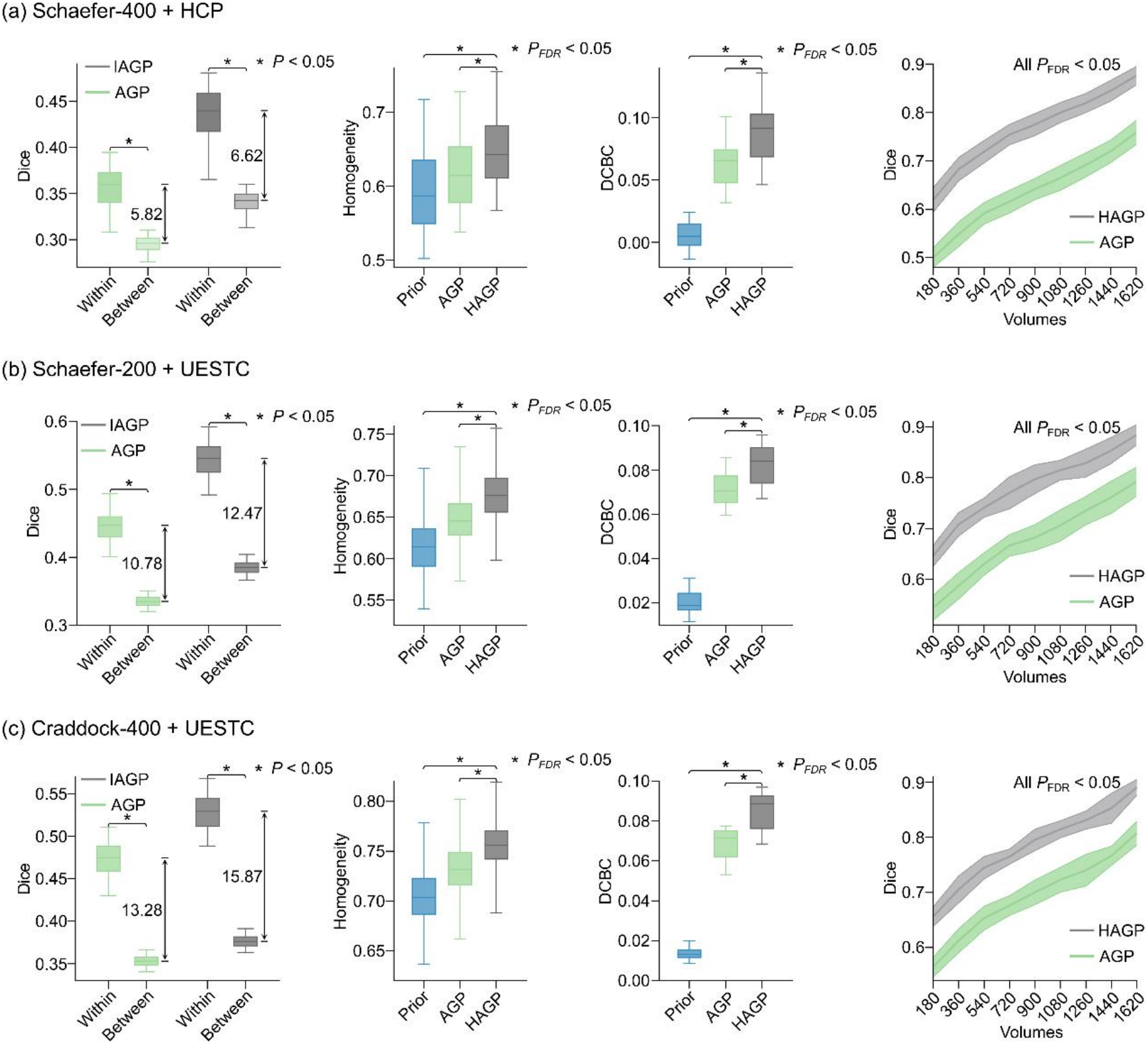
Validation across an independent dataset, atlas scale, and alternative atlas. Core analyses of fingerprinting, functional homogeneity, and robustness to scan length were repeated under three conditions: **(a)** the independent HCP 7-Tesla test-retest cohort; **(b)** a different parcellation scale (Schaefer-200 atlas); **(c)** an alternative atlas (Craddock-400 atlas).

## Discussion

We present HAGP, a framework for generating individualized brain atlases with greater functional homogeneity. Unlike conventional AGP, which applies a uniform region growing rule to all parcels, HAGP adaptively prioritizes the expansion of parcels with greater internal functional coherence. Across datasets and analysis conditions, HAGP improved topographic fingerprinting, increased within-parcel functional homogeneity and boundary sharpness, converged more rapidly to a stable individualized atlas with less data, and enhanced ASD classification performance.

The stronger fingerprinting capability of HAGP is attributable to its adaptive expansion strategy. Because parcel growth depends on local functional coherence, HAGP accommodates inter-individual variation in functional topography more flexibly than a uniform expansion rule (Li et al., 2021; Mueller et al., 2013). These results are consistent with evidence that individualized parcellations yield representations that are more stable within individuals and more discriminative between individuals (Kong et al., 2021; Li et al., 2022; Ma et al., 2022; Meng et al., 2021; Qiu et al., 2022), and may therefore support the identification of personalized neuromarkers (Dhamala et al., 2023; J. Li et al., 2025a). Notably, the gain in individual specificity did not come at the expense of cross-subject correspondence. HAGP retained substantial spatial homology with the prior atlas, which is essential for group-level inference and for direct comparison in case-control designs (C. Li et al., 2025; M. Li et al., 2019).

HAGP was designed to improve within-parcel functional homogeneity. The higher functional connectivity homogeneity and DCBC together indicate that it delineates parcels along local connectivity transitions. More homogeneous parcels allow a more meaningful reduction of high-dimensional fMRI data (Dhamala et al., 2023) and more interpretable units for subsequent connectivity analyses (Glasser et al., 2016; Gordon et al., 2016). In this study, functional homogeneity was quantified with Pearson’s correlation-based FC.

More than 200 alternative FC measures have been described, and these may capture different aspects of brain functional organization (Liu et al., 2025). Although current HAGP implementation optimizes parcels using correlation-based FC, the framework can be adapted to other connectivity metrics. Comparing atlases optimized for different measures may clarify which aspects of individual functional organization converge or diverge.

Faster convergence to a stable individualized atlas is relevant when scan time is limited. Reducing the data needed for a reliable subject-specific atlas would benefit clinical and task-based studies, in which extended rs-fMRI acquisitions are often impractical because of participant fatigue, compliance, or experimental constraints (Poldrack et al., 2013; Specht, 2020). Because functional atlases can vary with cognitive state (Salehi et al., 2020), the robustness of HAGP to short segments may also help map state-dependent functional organization in task paradigms. Individual differences in atlas topology have been linked to clinical measures, including symptom severity and disease progression (Li et al., 2022; Lynch et al., 2024). Applying HAGP across diagnostic categories may therefore help identify shared and distinct neural features of psychiatric disorders (Hettwer et al., 2022; Li et al., 2026; van den Heuvel & Sporns, 2019).

The enhanced ASD classification performance obtained with HAGP-derived ALFF features points to the translational potential of the framework. By delineating individual functional boundaries more precisely, HAGP may represent subject-specific spontaneous activity more faithfully and increase sensitivity to subtle alterations (Kong et al., 2021; Meng et al., 2021), which could in turn increase statistical power and clinical relevance relative to population-based atlases (Dhamala et al., 2023; Fan et al., 2021; M. Li et al., 2019). Our classification used ALFF, an established measure of local spontaneous activity (Liao et al., 2019; Yu-Feng et al., 2007), whereas ASD is also associated with widespread brain network dysfunction (He et al., 2025; Shan et al., 2024). Applying HAGP-derived atlases to network-based analyses is therefore a natural next step. More accurate parcellation may improve FC estimates and graph-theoretical measures and may help identify personalized neuromarkers alongside group-level differences (Dhamala et al., 2023; Dickie et al., 2018; J. Li et al., 2025a; Sui et al., 2020).

This study focused on individualized parcellation of the cerebral cortex. Subcortical, cerebellar and white matter functional architecture has received increasing attention (Hansen et al., 2024; Ji et al., 2024; J. Li et al., 2025b; Li et al., 2026; Zu et al., 2024). Detailed functional atlases are now available for subcortical nuclei (Tian et al., 2020; Yang et al., 2020), the cerebellum (Buckner et al., 2011; Nettekoven et al., 2024), and white matter (Nozais et al., 2023; Zhou, Li, Xu, et al., 2026). Extending HAGP to these brain structures would provide a more comprehensive account of individual differences in brain organization, and combining multimodal imaging may yield individualized parcellations with greater biological interpretability (Glasser et al., 2016; Lu et al., 2024; Zhou, Li, Xu, et al., 2026).

Several limitations should be noted. HAGP refines parcel boundaries through iterative region growing and therefore captures “border” variation in functional networks (Dworetsky et al., 2024). It does not capture “ectopic” variation, in which a functionally coherent unit is spatially separate from its network. A more flexible approach would allow parcel number to vary across individuals by splitting or merging parcels according to their internal homogeneity (Blumensath et al., 2013), but this would complicate the establishment of correspondence across individuals for statistical analysis and may require more advanced alignment methods (Liang et al., 2025).

In summary, HAGP adapts region growing to local functional homogeneity to generate individualized brain atlases. It captured individual-specific functional topography while retaining correspondence with the prior group-level atlas, and improved functional homogeneity, robustness with shorter scans and ASD classification. As imaging neuroscience moves toward precision approaches, tools such as HAGP that generate reliable and interpretable individual-level brain maps may help identify personalized neural signatures of cognition, behavior and disease.

## Acknowledgments

This work was supported by the Hong Kong Research Grant Council (Grant Nos. SRFS2324-2S05, GRF12202124), the Guangdong and Hong Kong Universities “1+1+1” Joint Research Collaboration Scheme (2025A0505000011), the Hong Kong Baptist University Research Committee (Grant No. RC-SFCRG/23-24/SCI/06), the National Key R&D Program of China (2022YFC2009906), the National Natural Science Foundation of China (82622062, 62571105, 62473082), the Innovative Research Group of the Sichuan Provincial Natural Science Foundation (2026NSFSCZY0055), the Sichuan Science and Technology Program (2026NSFSC0377), and the Fundamental Research Funds for the Central Universities (ZYGX2024XJ054).

## Author contributions

C. Z., W. L. and J. L. designed the study. J. Z. conducted the primary analyses. S. Y. and W. L. conducted the validation analyses. W. L. and J. L. contributed to data curation. S. Y., W. L. and A. X. contributed to results visualization and interpretation. J. Z., S. Y. and A. X. drafted the manuscript. C. Z., J. L. and W. L. critically revised the manuscript. All authors reviewed and approved the final version.

## Data availability

The Human Connectome Project functional neuroimaging data are available at https://www.humanconnectome.org/software/connectomedb. The structural and functional neuroimaging data of ASD patients are available in ABIDE I, NYU dataset (https://fcon_1000.projects.nitrc.org/indi/abide/abide_I.html). The Schaefer-400 and Schaefer-200 atlases are available at CBIG/stable_projects/brain_parcellation/Schaefer2018_LocalGlobal/Parcellations. The Craddock-400 atlas is available at https://ccraddock.github.io/cluster_roi/atlases.html. The source code of HAGP framework is publicly available at https://github.com/Tito11-creater/Homogeneity-prioritized-Atlas-Guided-Parcellation.

